# Inter-Individual Differences in Combined Top-Down Influences on Visual Perception

**DOI:** 10.64898/2026.12.14.774076

**Authors:** Gargi Bhattacharjee, Shilpa Dang

## Abstract

Visual perception varies across individuals. We tested whether baseline sensitivity (β) relates to performance and working memory (WM) and motivation. We analyzed data from 29 participants, classified into High-β and Low-β groups using a psychometric model. We compared performance, WM-driven facilitation, motivational modulation, and effective perceptual sensitivity (effPS), reflecting their combined influence on perception. Pupil responses were assessed in two windows: after target onset and around response execution. High-β participants showed higher accuracy and efficiency, but no reaction-time difference. Cueing-related changes in reaction time were greater in Low-β group. Groups did not differ in individual WM or motivational contributions, but differed in effPS. Pupil analyses revealed motivational effects in both windows. Target-related pupil modulation was more evident in Low-β group. Thus, lower baseline sensitivity did not imply weaker top-down contributions. Rather, their combined expression in effPS suggests that lower sensitivity individuals may rely more on WM cueing to support perception.

## Introduction

Visual perception is not uniform across individuals. Even when performing the same task under comparable conditions, people differ in their ability to detect and discriminate visual information (Baker, 2013; Mollon et al., 2017).Such variability may arise from differences in sensory sensitivity as well as in the extent to which prior information and expectations shape perceptual processing (Baker, 2013; Tulver et al., 2019). Beyond these baseline differences, perception is also influenced by internal cognitive states, particularly working memory (WM) and motivation. Importantly, the extent to which these factors influence perception may itself vary across individuals.

Working memory and motivation provide distinct sources of top-down modulation of visual processing. Information maintained in WM can guide attention towards matching visual stimuli (Soto et al., 2008), although the magnitude and nature of this attentional guidance vary across individuals and task paradigms (Dowd et al., 2015; Soto et al., 2014). Similarly, monetary incentives can modulate attentional processing and visual task performance (Engelmann et al., 2009), while individuals differ in their sensitivity to rewards and the recruitment of cognitive mechanisms under motivational contexts (Heritage et al., 2018). These findings suggest that both perceptual abilities and top-down influences exhibit substantial inter-individual variability. However, whether these sources of variability are related remains unclear. In particular, whether differences in baseline perceptual sensitivity are accompanied by differences in the individual contributions of working memory and motivation, or in their combined expression during perceptual processing, remains to be established.

At the individual level, higher baseline perceptual sensitivity may be associated with stronger influences of WM and motivation on perceptual processing. Alternatively, baseline perceptual ability and the distinct influences of WM and motivation may represent relatively independent sources of individual variation, such that differences in initial perceptual ability do not necessarily translate into differences in the magnitude of top-down influences. At the combined level, however, the joint expression of baseline perceptual ability and top-down influences may give rise to differences in overall perceptual sensitivity during task performance. Whether such differences in overall perceptual sensitivity correspond to differences in behavioural performance across individuals is another important question. Addressing these questions requires examining inter-individual differences not only in behavioural performance but also in the individual and combined contributions of WM and motivation to perceptual processing. Understanding these differences may help explain why, even when faced with similar environmental information, some individuals detect or discriminate relevant cues more accurately than others, and why the same cognitive or motivational context may influence perceptual performance differently across individuals.

Recent work (Bhattacharjee & Dang, 2026) has demonstrated that visuospatial WM and motivation independently enhance perceptual sensitivity, contributing additively to visual discrimination performance. Building on this framework, the present study examined whether individual differences in baseline perceptual sensitivity are associated with differences in behavioural performance and in the individual and combined contributions of WM and motivation to perceptual processing. Using participant-specific estimates from the previously established Bayesian generalized linear psychometric model, which quantifies baseline perceptual sensitivity and the distinct contributions of WM and motivation, we classified individuals into high- and low-baseline-sensitivity groups and compared their perceptual accuracy, reaction time (RT), and efficiency, as well as their WM- and motivation-related influences on perceptual sensitivity. We further examined whether the combined expression of baseline sensitivity and these top-down influences, reflected in effective perceptual sensitivity, differed between the groups and corresponded to differences in behavioural performance. Finally, we examined pupil responses within two event-related windows corresponding to target presentation and response execution to assess whether WM and motivational influences on pupil dynamics differed between the groups. By integrating behavioural, computational, and physiological measures, this study aimed to characterize how individual differences in baseline perceptual ability relate to the distinct and combined influences of top-down cognitive and motivational factors on visual perception.

## Methods

### Participants

We obtained the data from (Bhattacharjee & Dang, 2026). The original study recruited 32 participants through an online recruitment system. All participants reported normal or corrected-to-normal vision and no history of neurological or psychiatric disorders. One participant was excluded due to poor discrimination performance in the neutral baseline condition, resulting in a behavioural sample of 31 participants (15 females; mean age = 23.07 ± 3.50 years). For the present study, analyses were restricted to the 29 participants with usable pupillometry data (14 females; mean age = 22.90 ± 3.50 years), following the exclusion of two additional participants due to excessive pupil-data loss. All participants provided written informed consent, and the study was approved by the Institute Ethics Committee, IIT Jodhpur (IEC/IITJ/2023-24/9.24).

### Experimental paradigm

Participants first completed a perceptual threshold task to determine an individualized target presentation duration corresponding to approximately 70% discrimination accuracy. The threshold was estimated using a double-random interleaved staircase procedure, followed by psychometric fitting (see (Bhattacharjee & Dang, 2026), for details).

Participants subsequently performed a visuospatial WM-guided perceptual discrimination task under different motivational conditions (**Fig. 1A**). On each trial, participants were instructed by a retro-cue to maintain one of the two sequentially presented peripheral spatial cues in working memory. After a delay, a briefly presented Landolt stimulus (target) appeared at one of 16 peripheral locations, and participants reported whether its gap was oriented to the left or right. The mean target presentation duration estimated from the perceptual threshold task was 142 ± 4 ms (mean ± SEM). The target appeared either at the actively maintained (cued) location or at a non-cued location (uncued or mismatched). Uncued trials involved target presentation at the previously presented but non-maintained spatial location, whereas mismatched trials involved target presentation at a location that had not been presented during the cue sequence. Motivation was manipulated through performance-contingent monetary incentives, with gain (+₹10 for correct responses), loss (−₹10 for incorrect responses), and neutral (no monetary consequence) conditions signaled by fixation color. Memory probe trials were interleaved to verify maintenance of the retro-cued location.

**Figure 1.**
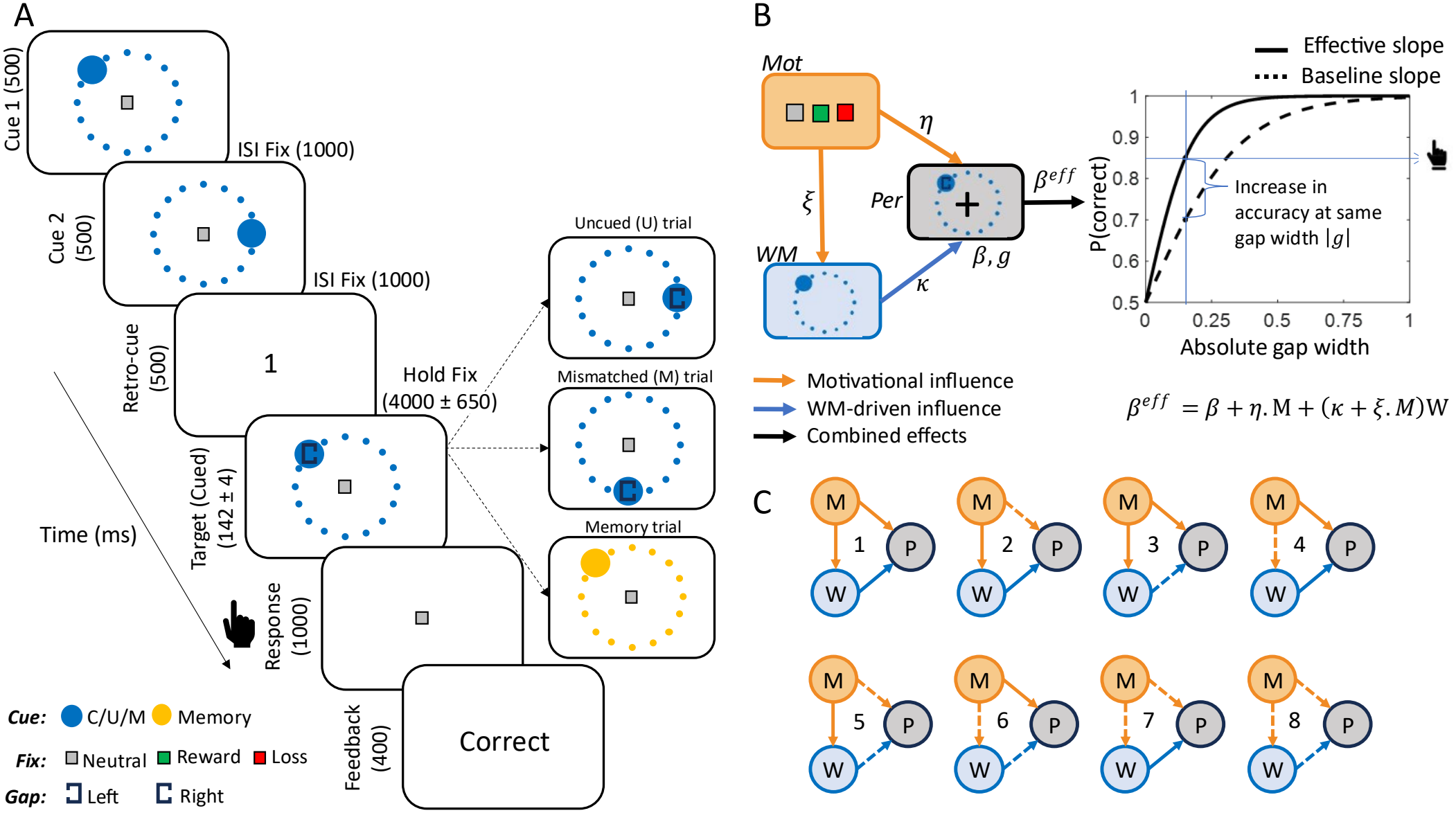
Experimental paradigm and computational modelling framework (adapted with permission from (Bhattacharjee & Dang, 2026)). (A) Schematic of the visuospatial working-memory-guided perceptual discrimination task, illustrating sequential cue presentation, retro-cue (1 or 2), target presentation, jittered WM retention interval, response, feedback (correct or incorrect), and four trial types (cued, uncued, mismatched, and memory-probe trials). The cues and retro-cue are separated by inter-stimulus intervals (ISIs) during which a central fixation (Fix) square is presented. Fixation color indicates the motivational condition. (B) Conceptual framework illustrating the influences of motivation (Mot) and working memory (WM) on perceptual sensitivity, the full candidate-model equation, and the corresponding psychometric functions for baseline and effective perceptual sensitivity. (C) Schematic representation of the eight nested candidate models differing in the inclusion of direct motivational (M) and working-memory (W) influences and their interaction on perception (P). Dashed arrows indicate the absence of a top-down influence from the corresponding factor.

Each participant completed 240 trials, comprising 192 perceptual trials and 48 memory-probe trials. The perceptual trials were divided equally across the three motivational conditions (64 trials each: neutral, gain, and loss). Within each motivational condition, 32 trials were cued and 32 were non-cued, with the latter equally divided between uncued and mismatched trials (16 trials each). Additionally, 16 memory-probe trials were interleaved within each motivational condition. The task began with the neutral condition, followed by the loss and gain conditions, presented in pseudo-random order. Short breaks were provided after every 40 trials.

Consistent with the findings in (Bhattacharjee & Dang, 2026), behavioural performance did not differ significantly between gain and loss conditions or between uncued and mismatched conditions. Accordingly, these conditions were pooled to yield a 2 × 2 design comprising Motivation (motivated, neutral) and WM (cued, non-cued) factors for present analyses.

### Computational modelling and parameter-based grouping

Perceptual performance reflects both an individual’s baseline ability to discriminate sensory information and the influence of top-down factors such as WM and motivation. However, behavioural measures such as accuracy and reaction time do not distinctly quantify these contributions. Computational modelling provides a way to separate them by estimating how perceptual sensitivity changes with stimulus strength and experimental conditions. Bhattacharjee & Dang (2026) have used a Bayesian generalized linear psychometric model to estimate participant-specific contributions to perceptual sensitivity. Within this general candidate-model framework, the model distinguished baseline perceptual sensitivity (β), representing sensitivity in the absence of WM and motivational influences, from WM-driven facilitation (κ) and direct motivational modulation (η), which quantify the respective contributions of these top-down factors, as well as a potential interaction through which motivation could modulate WM-driven facilitation (ξ; **Fig. 1B**). The full model formulation therefore allowed effective perceptual sensitivity (effPS; β^*eff*^) to reflect the combined expression of β, κ, η, and ξ across trial-wise experimental conditions, *M* and *W*, as follows:

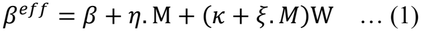

where, experimental conditions are encoded as binary vectors (M: motivated = 1, neutral = 0 and W: cued = 1, non-cued = 0). On each trial, the model used a logistic psychometric function to convert the product of effPS and stimulus strength (absolute gap width of the target) into the probability of a correct response. The slope of this function was determined by effPS, with higher sensitivity corresponding to a greater probability of correct discrimination for a given gap width (**Fig. 1B**).

To determine how these influences jointly shaped perceptual sensitivity, we compared eight nested candidate models that differed in whether they included baseline sensitivity, direct WM-driven facilitation, direct motivational modulation, and motivational modulation of WM-driven facilitation (**Fig. 1C**). The winning model (Model 4) included baseline sensitivity, WM-driven facilitation, and direct motivational modulation as independent additive components, but did not include the interaction between motivation and WM. Accordingly, in the winning model, trial-wise effPS was determined by the additive contributions of β, κ, and η, weighted by the corresponding experimental conditions, *M* and *W* (encoded as binary vectors M: motivated = 1, neutral = 0 and W: cued = 1, non-cued = 0). For the present study, we used the participant-specific parameter estimates from this previously established winning model. Participants were divided at the median β into High-β (n = 14) and Low-β (n = 15) groups. This enabled us to examine whether baseline perceptual sensitivity was associated with differences in behavioural performance, the individual contributions of WM and motivation, and their combined expression in effPS.

### Statistical analysis: Behavioural data and computational parameters

Participants were divided at the median β into High-β (n = 14) and Low-β (n = 15) groups. Behavioural performance was assessed using accuracy, reaction time (RT) on correct trials, and efficiency (accuracy/RT) across the four conditions. Each measure was analyzed using a 2 × 2 × 2 mixed analysis of variance (ANOVA) with Group (High-β, Low-β) as the between-subject factor and Motivation (motivated, neutral) and WM (cued, non-cued) as within-subject factors. Individual WM-driven facilitation (κ) and direct motivational modulation (η) parameters were compared between groups using independent-samples t-test at p < 0.05.

To examine the combined expression of baseline perceptual sensitivity and top-down influences, trial-wise effective perceptual sensitivity was calculated using participant-specific β, κ, and η estimates from the winning model. Condition-wise effPS values were then analysed using the same 2 × 2 × 2 mixed ANOVA.

### Pupillometry preprocessing and analysis

Pupil diameter was recorded at 120 Hz and pre-processed using custom MATLAB routines. Blinks and periods of signal loss were reconstructed using linear interpolation, followed by low-pass filtering at 4 Hz. Pupil responses were z-scored separately within motivated and neutral conditions, with cued and non-cued trials normalized together within each condition (see (Bhattacharjee & Dang, 2026), for details).

To examine pupil responses associated with key events during perceptual processing, two windows of interest were defined: (i) a target-related window extending from target onset to approximately 200 ms, and (ii) a response-related window extending from 100 ms before to 100 ms after the response on each trial. Each window spanned a 200 ms duration. For each participant, mean pupil responses were extracted separately for the four experimental conditions within each window. These values were analysed using separate 2 × 2 × 2 mixed ANOVAs, with Group (High-β, Low-β) as the between-subject factor and Motivation (motivated, neutral) and WM (cued, non-cued) as within-subject factors.

## Results

### Distinct group differences in behavioural performance and perceptual sensitivity

Based on the median β (4.80), participants were classified into High-β (n = 14; 4.99 ± 0.01) and Low-β (n = 15; 3.49 ± 0.25) groups (independent samples t-test: *t*(27) = 5.73, *p* = 4.35 × 10^−6^). The 2 × 2 × 2 mixed ANOVAs revealed significant main effects of Group on efficiency (*F*(1, 27) = 10.63, *p* = 0.003) and accuracy (*F*(1, 27) = 27.00, *p* = 1.80 × 10^−5^), with higher performance in the High-β group (**Figs. 2A-B**). Motivation and WM showed significant main effects on all three performance measures: efficiency (Motivation: *F*(1, 27) = 78.24, *p* = 1.84 × 10^−9^; WM: *F*(1, 27) = 54.01, *p* = 6.63 × 10^−8^), accuracy (Motivation: *F*(1, 27) = 65.62, *p* = 1.06 × 10^−8^; WM: *F*(1, 27) = 24.27, *p* = 3.71 × 10^−5^), and RT (Motivation: *F*(1, 27) = 25.94, *p* = 2.37 × 10^−5^; WM: *F*(1, 27) = 71.58, *p* = 4.50 × 10^−9^). No significant two-way or three-way interactions were observed for either efficiency or accuracy (all *p* ≥ 0.084). No significant group difference was observed in RT (*F*(1, 27) = 1.52, *p* = 0.23; **Fig. 2C**). However, a significant Group × WM interaction was observed for RT (*F*(1, 27) = 4.49, *p* = 0.04), indicating a greater difference in RT between cued and non-cued trials in the Low-β group than in the High-β group.

**Figure 2.**
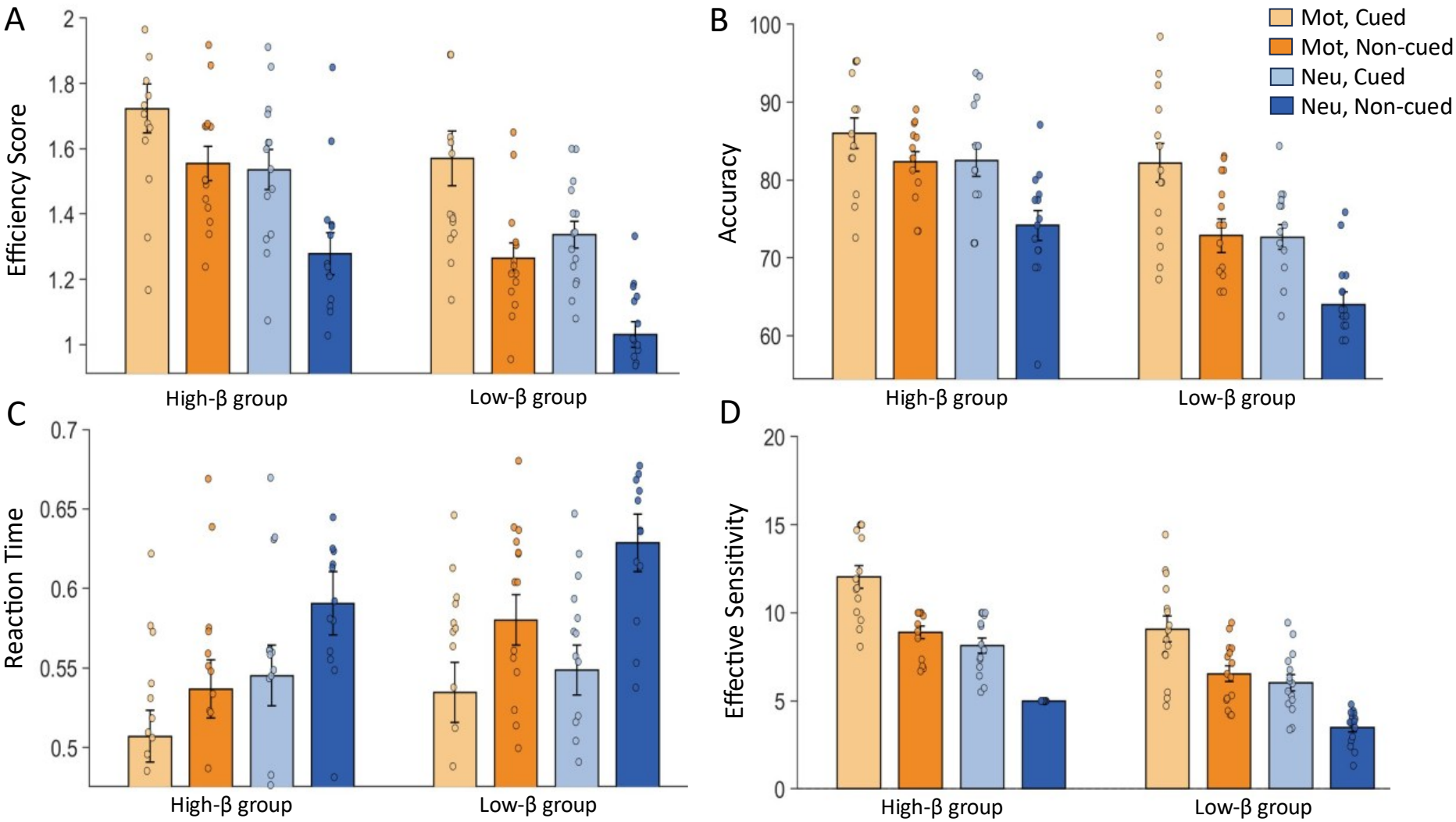
Behavioural performance and model-derived effective perceptual sensitivity across baseline sensitivity groups. (A) Efficiency scores, (B) accuracy, and (C) reaction times across the four experimental conditions in the High-β and Low-β groups. (D) Model-derived effective perceptual sensitivity across the four conditions in the two groups. Bars represent mean values, error bars indicate SEM, and individual markers represent participants. Mot, motivated; Neu, neutral.

Although κ and η were numerically higher in the High-β group (κ: 3.15 ± 0.43 vs 2.54 ± 0.45; η: 3.90 ± 0.36 vs 3.06 ± 0.35), neither difference was statistically significant (κ: *t*(27) = 0.96, *p* = 0.34; η: *t*(27) = 1.68, *p* = 0.11); indicating that WM-driven facilitation (κ) and direct motivational modulation (η) were comparable between the High-β and Low-β groups. However, the 2 × 2 × 2 mixed ANOVA on effective perceptual sensitivity revealed significant main effects of Group (*F*(1, 27) = 17.95, *p* < 0.001), Motivation (*F*(1, 27) = 191.64, *p* < 0.001), and WM (*F*(1, 27) = 82.24, *p* < 0.001; **Fig 2D**). The Group effect indicated higher overall effPS in the High-β group than in the Low-β group. No significant two-way or three-way interactions were observed (all *p* ≥ 0.105), indicating that the effects of Motivation and WM on effPS did not differ significantly between groups.

Taken together, the findings suggest that lower baseline perceptual sensitivity does not necessarily imply weaker WM-driven or motivational modulation. Despite differences in baseline sensitivity, the groups showed comparable κ, η, and WM- and motivation-related effects on effPS. However, overall effPS remained higher in the High-β group, accompanied by higher accuracy and efficiency. Thus, inter-individual differences in perceptual performance appear to be more closely associated with differences in overall perceptual sensitivity than with the individual contributions of WM or motivation.

### Window-based pupillometry

Mean pupil responses were analysed within two event-related windows: the target window (Window 1: 0–200 ms after target onset) and the response window (Window 2: 100 ms before to 100 ms after the response; 564–764 ms). Separate 2 × 2 × 2 mixed ANOVAs were performed for each window (**Fig. 3**).

**Figure 3.**
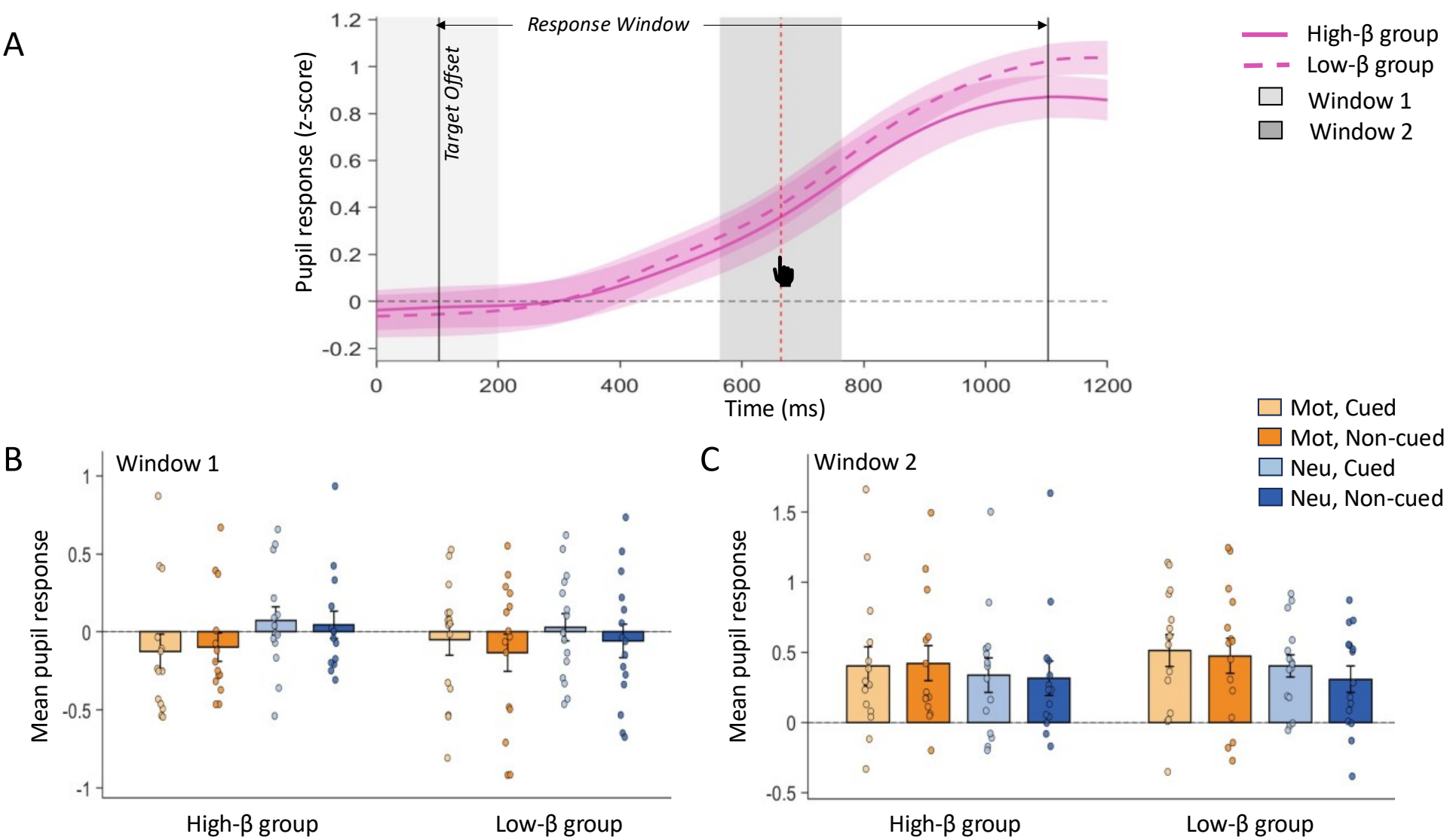
Window-based pupillometry analysis across baseline sensitivity groups. (A) Mean time-course of z-scored pupil responses in the High-β (solid line) and Low-β (dashed line) groups. Shaded regions indicate SEM around the group means. Grey shaded areas represent the two windows of interest: Window 1 (target presentation; 0–200 ms after target onset) and Window 2 (response-related; 100 ms before to 100 ms after response). (B, C) Mean pupil responses across the four experimental conditions in Window 1 and Window 2, respectively, for the High-β and Low-β groups. Bars represent mean values, error bars indicate SEM, and individual markers represent participants. Mot, motivated; Neu, neutral.

In the target window, the ANOVA revealed a significant main effect of Motivation (*F*(1, 27) = 5.92, *p* = 0.02), whereas the main effects of Group (*F*(1, 27) = 0.04, *p* = 0.84) and WM (*F*(1, 27) = 3.72, *p* = 0.06) were not significant (**Fig. 3A**). The Group × WM interaction was at borderline (*F*(1, 27) = 4.02, *p* = 0.05), while the remaining interactions were not significant (all *p* ≥ 0.37). Follow-up comparisons of cued and non-cued trials within each group revealed no significant difference in the High-β group (*p* = 0.94), but a significantly higher pupil response for cued than non-cued trials in the Low-β group (mean difference = 0.08, *p* = 0.04). Thus, although the between-group interaction did not reach statistical significance, the within-group comparisons suggested that cueing-related modulation of pupil responses was more evident in the Low-β group during early target processing.

In the response window, a significant main effect of Motivation was also observed (*F*(1, 27) = 4.67, *p* = 0.04), whereas the main effects of Group (*F*(1, 27) = 0.13, *p* = 0.72) and WM (*F*(1, 27) = 2.15, *p* = 0.15) were not significant. None of the two-way or three-way interactions reached significance (all *p* ≥ 0.16; **Fig. 3B**).

Taken together, pupil responses showed motivational modulation in both event-related windows, while the pattern of WM-related modulation was more apparent during early target processing. This pattern may be considered in the context of trial-wise effective perceptual sensitivity, which integrates baseline perceptual sensitivity with WM-driven and motivational influences. One possible interpretation is that, for individuals with higher baseline perceptual sensitivity, perceptual processing may be less dependent on the additional influence of spatial cueing, whereas individuals with lower baseline sensitivity may show greater modulation by whether the target appears at the cued or non-cued location.

## Discussion

The present findings extend previous work on individual differences in visual perception (Baker, 2013; Mollon et al., 2017). by showing that variability in perceptual performance is related not only to baseline perceptual sensitivity but also to its combined expression with top-down influences. Participants with higher baseline sensitivity showed higher accuracy, efficiency, and overall effective perceptual sensitivity. However, the groups did not differ significantly in the individual contributions of working memory and motivation. This suggests that baseline perceptual ability and the magnitude of top-down contributions may represent partly independent sources of individual variation. Previous studies have established that WM representations guide visual attention towards matching stimuli (Soto et al., 2008), although the extent of this guidance varies across individuals and task paradigms (Dowd et al., 2015). Our findings extend this perspective by showing that comparable individual WM and motivational contributions can nevertheless combine with different baseline sensitivity levels to produce differences in overall effPS. Thus, lower baseline sensitivity does not necessarily imply weaker top-down influences; rather, the combined expression of these influences may shape perceptual performance differently across individuals. The pupillometry findings provide a physiological perspective on these differences. Cue-related pupil responses were more evident in the Low-β group during early target processing, suggesting that spatial WM cueing may play a more prominent role when baseline perceptual sensitivity is lower. This is consistent with evidence that WM can guide attention at early stages of visual processing (Soto et al., 2008; Hollingworth et al., 2013). In contrast, motivational effects on pupil responses were observed in both groups, broadly consistent with the comparable motivational contributions estimated by the computational model.

Bhattacharjee & Dang (2026) have demonstrated in their findings that WM and motivation make independent, additive contributions to perceptual sensitivity, while their pupil-related effects unfold over distinct temporal periods. The present findings add an individual-differences perspective to this framework, suggesting that although the individual contributions of WM and motivation may be comparable across baseline sensitivity groups, their combined expression in perceptual processing and associated pupil responses may depend on an individual’s baseline level of perceptual sensitivity.

## Declaration of Generative AI Use

Generative AI tool ChatGPT (OpenAI, GPT-6; accessed December 2026), was used to assist with language refinement, grammar correction, improving manuscript clarity, and structuring written content.

## References

Baker, D. H. (2013). What Is the Primary Cause of Individual Differences in Contrast Sensitivity? PLoS ONE, 8(7). 10.1371/journal.pone.0069536

Bhattacharjee, G., & Dang, S. (2026). Distinct Computational and Temporal Mechanisms Underlie the Joint Effects of Motivation and Working Memory on Perceptual Sensitivity. 10.64898/2026.07.10.737658

Dowd, E. W., Kiyonaga, A., Egner, T., & Mitroff, S. R. (2015). Attentional guidance by working memory differs by paradigm: An individual-differences approach. Attention, Perception, and Psychophysics, 77(3), 704–712. 10.3758/s13414-015-0847-z

Engelmann, J. B., Damaraju, E., Padmala, S., & Pessoa, L. (2009). Combined effects of attention and motivation on visual task performance: Transient and sustained motivational effects. Frontiers in Human Neuroscience, 3(MAR). 10.3389/neuro.09.004.2009

Heritage, A. J., Long, L. J., Woodman, G. F., & Zald, D. H. (2018). Personality correlates of individual differences in the recruitment of cognitive mechanisms when rewards are at stake. Psychophysiology, 55(2). 10.1111/psyp.12987

Mollon, J. D., Bosten, J. M., Peterzell, D. H., & Webster, M. A. (2017). Individual differences in visual science: What can be learned and what is good experimental practice? Vision Research, 141, 4–15. 10.1016/j.visres.2017.11.001

Soto, D., Hodsoll, J., Rotshtein, P., & Humphreys, G. W. (2008). Automatic guidance of attention from working memory. In Trends in Cognitive Sciences (Vol. 12, Number 9, pp. 342–348). 10.1016/j.tics.2008.05.007

Soto, D., Rotshtein, P., & Kanai, R. (2014). Parietal structure and function explain human variation in working memory biases of visual attention. NeuroImage, 89, 289–296. 10.1016/j.neuroimage.2013.11.036

Tulver, K., Aru, J., Rutiku, R., & Bachmann, T. (2019). Individual differences in the effects of priors on perception: A multi-paradigm approach. Cognition, 187, 167–177. 10.1016/j.cognition.2019.03.008

Hollingworth, A., Matsukura, M., & Luck, S. J. (2013). Visual Working Memory Modulates Rapid Eye Movements to Simple Onset Targets. Psychological Science, 24(5), 790–796. 10.1177/0956797612459767

